# Mapping the biogeography of bile acid metabolism in the gut with activity-based imaging

**DOI:** 10.64898/2026.12.10.773095

**Authors:** Qiuyu Zheng, Bibudha Parasar, Nicole Yatskar, Haein Kim, Julian Morales, Pamela V. Chang

## Abstract

Bile acids are oxidized sterol metabolites that play important roles in digestion, nutrient absorption, and receptor signaling. A limited number of primary bile acids produced in the liver are chemically diversified in the intestines by the gut microbiota into a vast, diverse pool of secondary bile acids. The critical gatekeeping microbial enzymes required for subsequent conversion of liver-derived bile acids into bacterially modified bile acids are bile salt hydrolases (BSHs), which are consequently thought to control the overall composition of the circulating bile acid pool within the host. Despite the importance of these gut bacterial enzymes, the localization of their sites of action within the intestines remains unknown due to a lack of tools to reveal this important spatiotemporal information. Identifying the biogeography of BSH activities in the gut will enable a functional understanding of specific microbes in controlling bile acid metabolism during health and disease. Here, we develop an activity-based imaging strategy termed **B**ile **S**alt **H**ydrolase**-A**ctivity **T**agging and **L**ocalization **A**cross **S**pace (BSH-ATLAS) that leverages clickable probes and fluorescence in situ hybridization to visualize and identify BSH activities in cultured gut anaerobes and intact murine intestinal tissue. Using BSH-ATLAS, we mapped the biogeography of BSH activities in different regions of the intestines and identified BSH activities derived from specific bacterial taxa in their native environment. We envision that this technology will uncover mechanistic insights into the spatial organization of BSH-active microbes in the gut and functional relationships between BSH activities and host physiology.

**TOC graphic:** 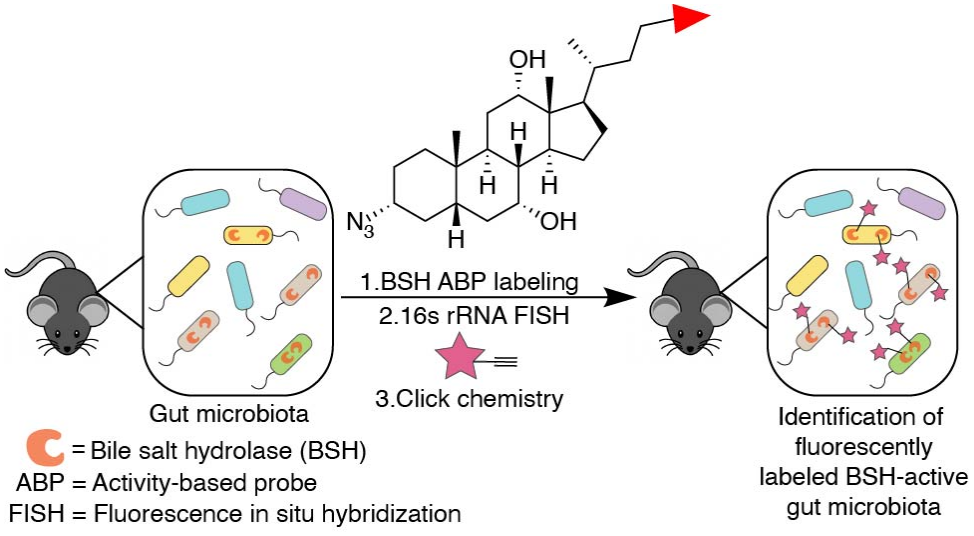

## Introduction

The gut microbiota comprise a complex ecosystem of microorganisms, including trillions of bacteria, that are found in exceedingly high densities within the intestines ^1–3^. Collectively, these microbes possess the biosynthetic machinery to produce hundreds of thousands of small-molecule metabolites in the gut that reach physiologically relevant concentrations throughout the body ^4–6^. Many metabolites have significant impacts on host health, affecting immunity, metabolism, and gut microbial composition ^7–9^. However, metabolic pathways are often shared across different consortia of gut microbiota and presence alone does not establish which bacteria are metabolically active ^10^. Moreover, identifying the precise locations of distinct metabolically active bacteria in the intestines remains a challenge due to a lack of tools to probe their activities. Connecting microbial metabolic activity with bacterial identity and spatial location is therefore crucial for understanding how gut microbial communities influence host physiology. Furthermore, changes in the localization of metabolically active microbes could serve as hallmarks of pathological states.

Current approaches for probing microbial metabolic function within microbiomes often rely on bulk measurements that do not preserve spatial context ^11^. Consequently, community-level measurements of metabolic potential and metabolite abundance cannot directly resolve the organization of enzymatic activities within intestinal microbial communities. Bile acid metabolism provides a biologically important setting in which to address this challenge. Bile acids are cholesterol-derived metabolites produced in the liver that are extensively modified by the gut microbiota to produce a vast and chemically diverse collection of bile acid metabolites that enter host circulation and are subjected to further metabolic biochemical transformations by both the host and the gut microbiota ^12,13^. These steroidal metabolites serve as distinct chemical messengers that signal through numerous host receptors throughout the body, including the farnesoid X receptor, Takeda-G-protein coupled receptor 5, pregnane X receptor, and vitamin D receptor ^14^. Their downstream pathways affect numerous physiological processes and impact many diseases, including type 2 diabetes, inflammatory bowel disease, and colorectal cancer ^15–18^.

The critical gatekeeping enzymes of bacterial bile acid metabolism in the gut are bile salt hydrolases (BSHs), cysteine hydrolases from the N-terminal nucleophile (Ntn) hydrolase superfamily that deconjugate glyco- and tauro-conjugated bile acids produced in the liver (Figure S1) ^19,20^. This class of microbial enzymes is thought to control the size and composition of the overall bile acid pool within the host because its deconjugation reaction lies upstream of the key 7-alpha dehydroxylation step that produces the secondary bile acids deoxycholate and lithocholate from primary bile acids such as glyco- and tauro-cholate and chenodeoxycholate, respectively ^21^. Despite the importance of BSHs in bile acid metabolism, however, far less is known regarding their enzymatic activities, regulation, and localization in the gut because these enzymes are expressed by thousands of distinct bacterial taxa across the entire gut microbiome ^22^. Additionally, the known scope of BSH-mediated bile acid metabolism has recently been expanded due to discoveries of BSH activity as an *N*-acyltransferase to produce microbially-conjugated bile acids to alternative amines than glycine and taurine, which greatly enlarges the number of distinct bile acid metabolites within the host ^23–27^. A recent study used spatial metabolomics of a model community of several *bsh*-expressing bacteria in gnotobiotic mice coupled to metabolomics and proteomics and found that BSH activity increases from the small to large intestine ^28,29^. Although these and additional findings reveal regional differences in BSH activity, the identities and precise locations of individual bacteria contributing to this activity within complex intestinal communities remain obscure ^30–32^.

Resolving this gap in knowledge requires tools that connect enzymatic activity with bacterial identity while preserving the spatial organization of microbial communities. Metagenomics and metabolomics have provided substantial insight into microbiome composition and metabolism, but conventional analyses using bulk intestinal material or homogenized samples do not retain these relationships ^33^. As a result, the biogeography of these complex ecosystems remains unseen, and the spatial heterogeneity of these microbial communities that may underlie their function is often overlooked. This challenge illustrates a broad technological need to map microbial enzymatic activities in their native spatial context. To address this critical technological demand, we have focused on BSHs as a model enzyme family to develop an activity-based imaging strategy that we term **BSH-A**ctivity **T**agging and **L**ocalization **A**cross **S**pace (BSH-ATLAS) to visualize bacterial species harboring BSH activity within intact intestinal tissue while preserving microbial ecology.

This chemical platform employs an activity-based probe (ABP) specific for BSH that comprises of a cholic acid-derived recognition scaffold and an acyloxymethylketone covalent warhead that selectively reacts with cysteine residues (Ch-AOMK, Figure 1A) ^34,35^. The chemical probe also bears an azido click chemistry handle that enables secondary tagging with a fluorophore-alkyne conjugate using copper(I)-catalyzed azide-alkyne cycloaddition (CuAAC) to image labeled enzymes within the intestinal tissue. BSH-ATLAS combines this ABP with fluorescence in situ hybridization (FISH) to simultaneously visualize BSH activity and taxonomy, providing the spatial localization of bacteria that express BSH activity in their native habitat. Here, we have leveraged this chemical strategy to image gut bacteria with BSH activity in cultured human gut bacteria and the mouse gut microbiota.

**Figure 1.**
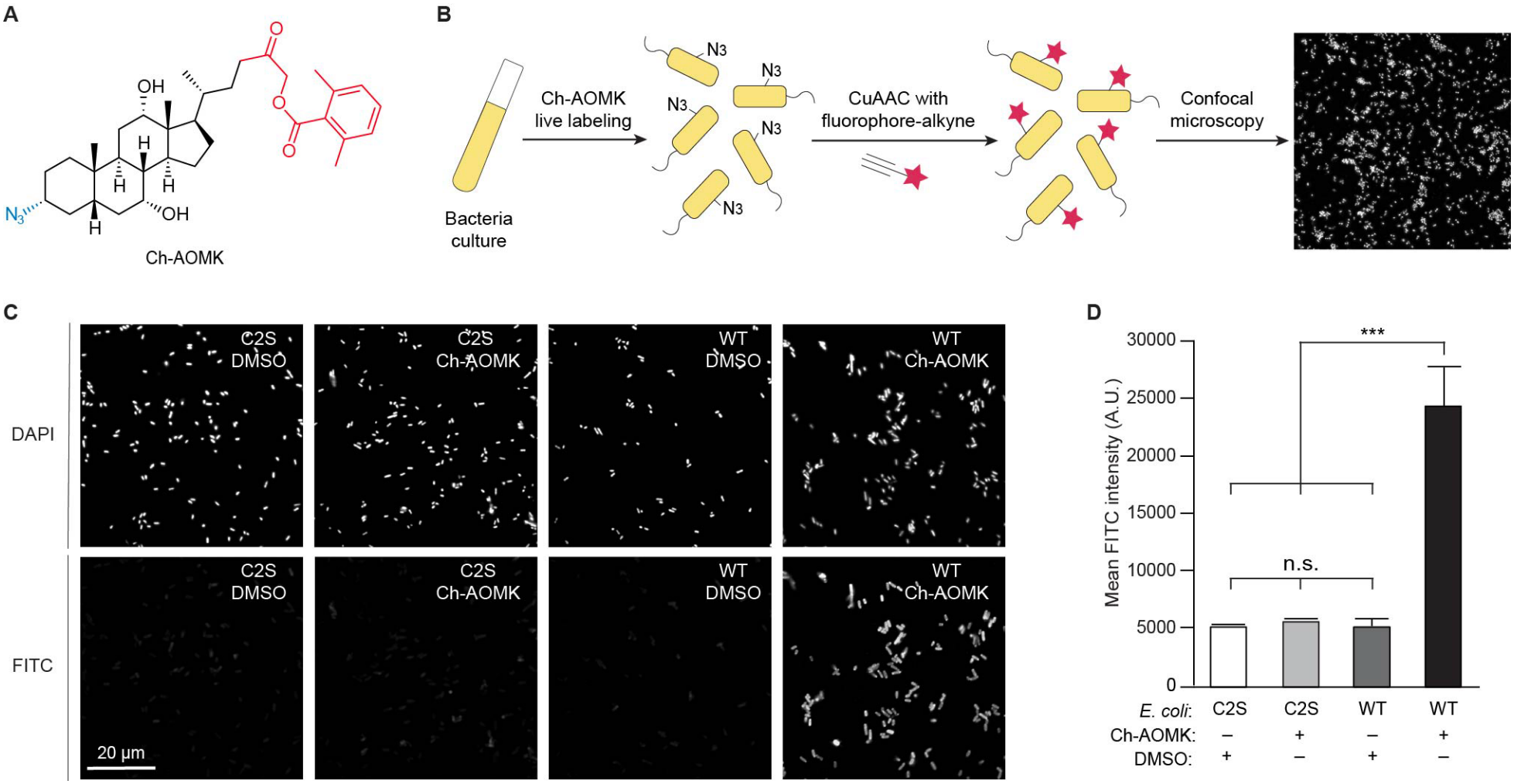
A chemical strategy leveraging an activity-based probe (ABP) can visualize bile salt hydrolase (BSH) activity in *Escherichia coli* overexpressing BSH. (A) Structure of BSH ABP, Ch-AOMK. Red = covalent warhead, blue = click chemistry handle. (B) Strategy for activity-based imaging of BSH-expressing bacteria cells using Ch-AOMK and copper(I)-catalyzed azide-alkyne cycloaddition (CuAAC). (C-D) *Escherichia coli* engineered to overexpress wildtype (WT) or catalytically inactive mutant (Cys2Ser, C2S Mut) *Clostridium perfringens* BSH were incubated with vehicle (DMSO) or Ch-AOMK (100 μM) during induction of BSH expression and an additional 8 h at 37 °C, followed by CuAAC tagging with AzDye488-alkyne, and (C) imaging by confocal microscopy after DAPI staining, or (D) flow cytometry analysis. A.U. = arbitrary unit. Error bars represent the standard deviation from the mean. One-way ANOVA with post hoc Tukey test: *** p < 0.001, n.s. = not significant, n = 3.

Using BSH-ATLAS to visualize and quantify relative BSH activity across different regions of the large intestine, we have discovered that BSH activity detected by Ch-AOMK is greater in the mouse colon compared to the cecum. Although BSH activity is provided by dominant bacterial phyla, including *Bacteroidetes* and *Firmicutes*, confocal microscopy with BSH-ATLAS further revealed that the activity visualized by Ch-AOMK is mostly provided by the bacterial order *Bacteroidales* ^36^. Collectively, these results highlight the utility of our chemical technology for identifying, visualizing, and localizing BSH activity, an important gatekeeping function of the gut microbiota, with spatial precision in the intact intestinal tissue. This activity-based imaging strategy expands the existing toolkit for microbiome science by furnishing molecular insight into the spatial organization of gut microbiota-associated enzymatic activities, which could illuminate microbial functions within a complex ecosystem.

## Results and Discussion

### ABP visualizes BSH overexpressed in *Escherichia coli*

To demonstrate that our chemical approach can visualize BSH activity in bacteria, we first determined that Ch-AOMK labels overexpressed *Clostridium perfringens* choloylglycine hydrolase (CGH) in the model organism *E. coli*. As a negative control, we also utilized *E. coli* overexpressing a catalytically inactive CGH that has its active site cysteine mutated to serine (C2S mutant) ^34,37^. We cultured these *E. coli* strains in the presence or absence of Ch-AOMK and then labeled the bacteria with AzDye488-alkyne using CuAAC, followed by staining with the nuclear dye DAPI and confocal microscopy (Figure 1B). Compared to vehicle control, we found that the probe revealed robust labeling of *E. coli* expressing wildtype (WT) CGH, whereas the C2S mutant exhibited background fluorescence (Figure 1C). To quantify the fluorescence signal, we also analyzed these bacterial samples using flow cytometry and found that Ch-AOMK labeling was approximately four-fold over background (Figure 1D). Together, these results demonstrate that our strategy can image BSH activity in bacteria, supporting its application in BSH-ATLAS.

### ABP visualizes BSH endogenously expressed by gut anaerobes

Next, we determined that our approach can detect endogenous BSH activity expressed by human gut anaerobes. In these studies, we selected common BSH-expressing bacterial strains representing diverse taxa: *Lactiplantibacillus plantarum*, *Bifidobacterium bifidum*, *Bifidobacterium longum* subsp. *infantis*, and *Bacteroides fragilis*. For each bacterial strain, we first determined the bacterial growth phases with maximal BSH activity by labeling bacterial lysates collected at various timepoints with Ch-AOMK, followed by CuAAC tagging with AZDye488-alkyne and in-gel fluorescence analysis (Figure S2). We then cultured these bacteria in the presence of nontoxic doses of Ch-AOMK or vehicle at the timepoints corresponding to maximal BSH activity, followed by CuAAC tagging with AZDye488-alkyne, DAPI staining, and confocal microscopy as above (Figure S2, Figure 1B). As a negative control, we used the commensal *E. coli* Nissle 1917, which does not encode *bsh*.

We found that our strategy can detect BSH activity in the gut anaerobes that express BSH, whereas *E. coli* Nissle 1917 exhibited minimal fluorescence (Figure 2). Importantly, the probe was not toxic during bacterial culture, as determined by bacterial growth curves and propidium iodide staining measured by flow cytometry, compared to a vehicle-treated culture (Figure S3). As a negative control, we also used a mutant strain of *L. plantarum*, which does not have BSH activity as determined by a biochemical activity assay^38^ because it is a quadruple knockout of all four of its *bsh* genes, and displayed minimal background labeling (Figure 2A, F, Figure S4A) ^39^. To assess whether the labeling was specific to BSH activity, we pre-treated wildtype *L. plantarum* with a BSH pan-inhibitor (Compound 7) ^40^ before incubation with Ch-AOMK. We found that the fluorescence signal can be competed by the inhibitor, suggesting that the labeling is BSH-specific (Figure S4B-D). Fluorescence quantification by flow cytometry showed that the labeling was 3–4-fold over background signal for each BSH-expressing bacterial strain (Figure 2F-I). These results demonstrate that our approach can image active BSHs from human gut bacteria.

**Figure 2.**
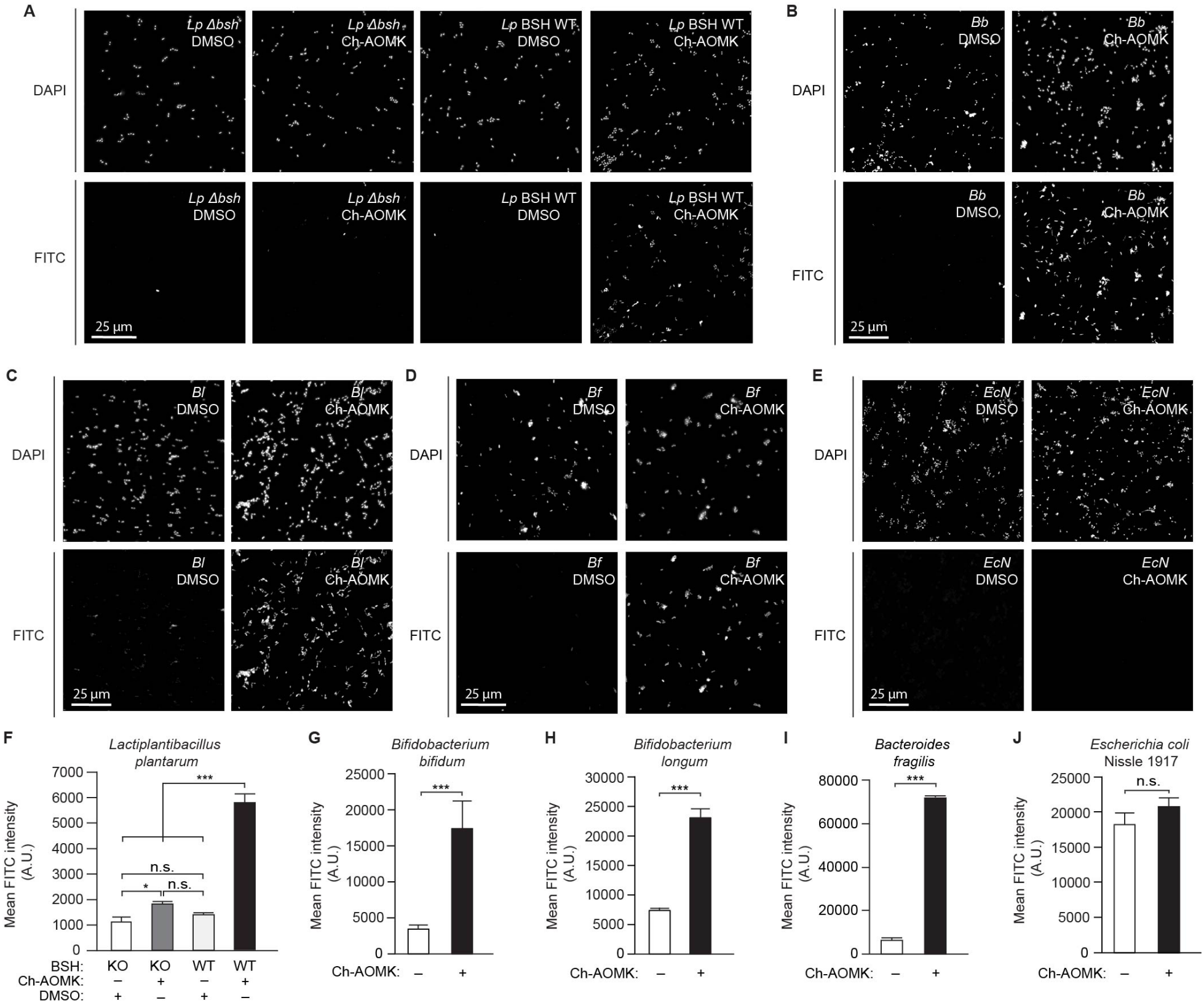
ABP visualizes BSH activity in human gut anaerobic bacteria endogenously expressing BSH. (A,F) *Lactiplantibacillus plantarum* (*Lp*), (B,G) *Bifidobacterium bifidum* (*Bf*), (C,H) *Bifidobacterium longum* (*Bl*), (D,I) *Bacteroides fragilis* (*Bf*), and (E,J) *E. coli* Nissle 1917 (*EcN*) cultures were incubated with vehicle (DMSO) or Ch-AOMK (100 μM) for (A,E,F,J) 16 h or (B-D,G-I) 24 h at 37 °C. Labeled bacteria were tagged by CuAAC with AzDye488-alkyne, and (A-E) imaged by confocal microscopy after DAPI staining, or (F-J) analyzed by flow cytometry. A.U. = arbitrary unit. Error bars represent the standard deviation from the mean. One-way ANOVA with post hoc Tukey test: * p < 0.05, *** p < 0.001, n.s. = not significant, n = 3.

### BSH-ATLAS enables imaging of BSH biogeography within the intestines

To determine if this strategy can detect BSH activity in vivo within specific pathogen free (SPF) mice, we first determined nontoxic doses of Ch-AOMK in wildtype C57BL/6 mice (Figure S5A). A nontoxic dose of Ch-AOMK inhibited BSH activity as measured by biochemical assays using fecal bacterial lysates, providing functional evidence that Ch-AOMK covalently labels BSH in vivo (Figure S5B). We then evaluated whether Ch-AOMK can visualize BSH activity within intestinal tissue using the BSH pan-inhibitor to assess labeling specificity. Mice were administered the BSH pan-inhibitor or vehicle, followed by Ch-AOMK or vehicle 3 h later (Figure 3A). The next day, the large intestines were harvested, and paraffin-embedded cecum and colon tissue sections were prepared. These samples were labeled by FISH with fluorescently labeled oligonucleotide probes targeting eubacteria to identify bacterial populations, followed by AZDye647-alkyne tagging with CuAAC, DAPI staining, and confocal microscopy ^41^. Ch-AOMK labeling was observed in both the cecum and colon of mice receiving the probe without inhibitor pretreatment. Background autofluorescence from food debris was also observed due to diet-derived plant material from the mouse chow ^42^. In contrast, mice pre-treated with the inhibitor before receiving Ch-AOMK and mice receiving vehicle alone exhibited minimal background labeling (Figure 3B-C).

**Figure 3.**
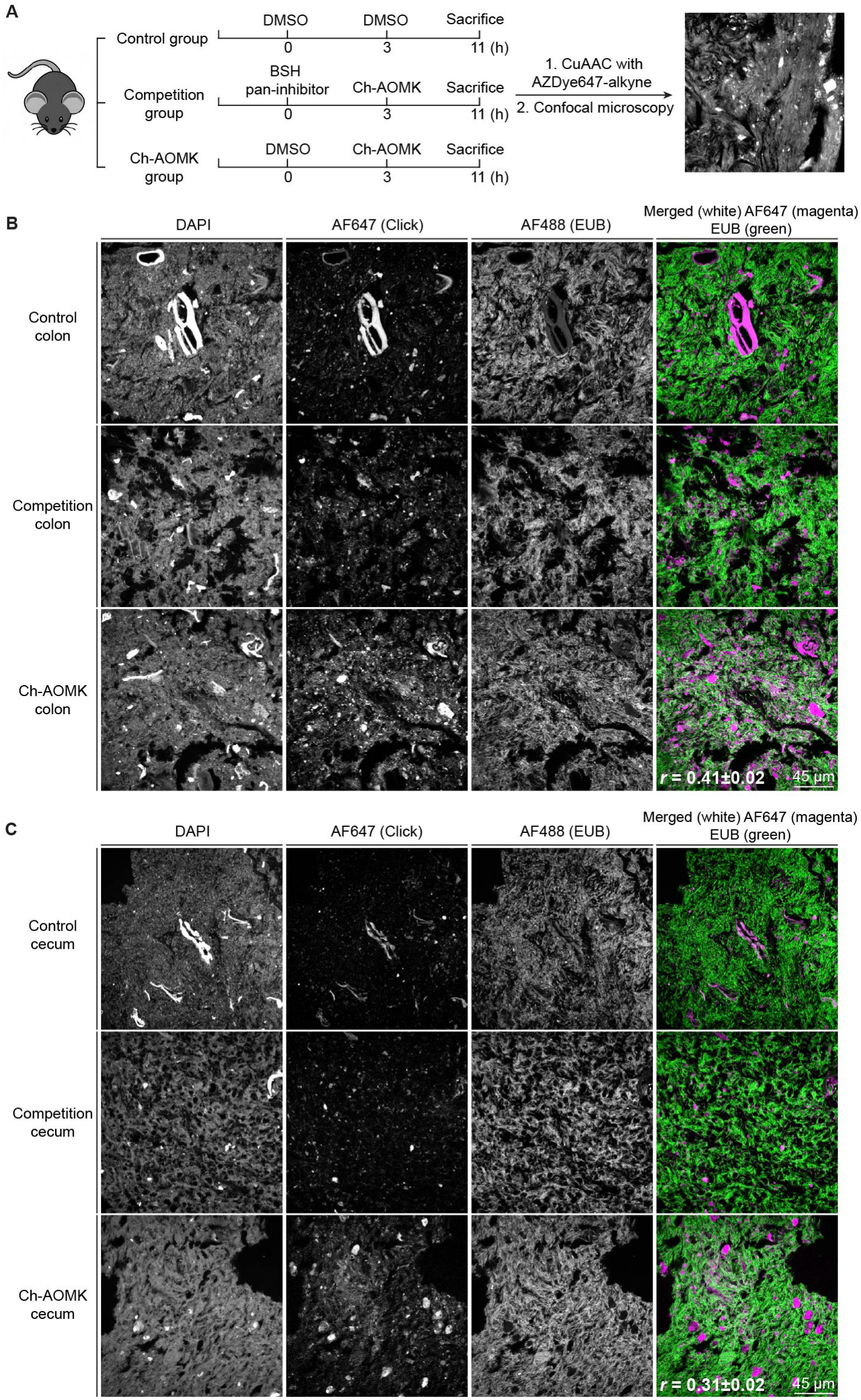
BSH-Activity Tagging and Localization Across Space (BSH-ATLAS) enables imaging and localization of BSH activity in the murine intestines. (A) Wildtype C57BL/6 mice were either pre-treated with vehicle or BSH pan-inhibitor (Compound 7), followed by vehicle (DMSO) or Ch-AOMK (100 mg/kg, oral gavage) 3 h later. After 8 h, colon and cecum tissues were paraffin embedded after fixation and sectioned. Samples were tagged by CuAAC with AzDye647-alkyne and stained with DAPI and fluorescence in situ hybridization (FISH) probe EUB338 (eubacteria). (B,C) Shown are representative images from three independent experiments. Pearson’s correlation coefficients (r) were calculated for n = 9 images per treatment group and reported as mean ± SD. One-way ANOVA with post hoc Tukey test: p < 0.001 for Ch-AOMK colon vs Ch-AOMK cecum.

Competition with the BSH pan-inhibitor abolished fluorescent signal from Ch-AOMK labeling, supporting that Ch-AOMK labeling is specific to BSH-active bacteria. To examine the spatial relationship between probe labeling and bacterial populations, we quantified the correlation between Ch-AOMK and eubacterial FISH fluorescence and found that the signals were positively correlated in both the colon and cecum (Pearson’s correlation coefficient, r = 0.41±0.02 in colon and 0.31±0.02 in cecum). We further determined that Ch-AOMK labeling was stronger in the colon than in the cecum, which is supported by previous reports of increasing deconjugated bile acids and BSH protein expression in the large intestine (Figure S6) ^28–30^. These results demonstrate that BSH-ATLAS enables spatial mapping of BSH biogeography by selectively imaging BSH activity in the intact murine intestinal tissue.

### BSH-ATLAS enables identification of BSH biogeography in the intestines

Finally, we applied BSH-ATLAS to identify BSH-active gut microbiota throughout the large intestine. C57BL/6 mice were administered Ch-AOMK or vehicle. Eight hours later, the large intestines were harvested, and paraffin-embedded cecum and colon tissues were sectioned. The tissue sections were labeled by FISH with fluorescently labeled oligonucleotide probes targeting eubacteria and two dominant taxa, *Bacteroidales* and *Firmicutes*, in which many bacterial genomes are reported to encode *bsh* genes and metagenomic assemblies find the majority of *bsh* gene abundance ^34,36,42^. The samples were then tagged with AZDye647-alkyne using CuAAC and stained with DAPI, followed by confocal imaging. We found that the majority of Ch-AOMK-labeled BSH activity in the colon and cecum are due to the presence of *Bacteroidales* rather than *Firmicutes* as assessed by Pearson’s correlation analysis (Figure 4, colon: r = 0.52±0.06 for *Bacteroidales* and 0.25±0.08 for *Firmicutes*, p < 0.001; cecum: r = 0.45±0.02 for *Bacteroidales* and 0.17±0.02 for *Firmicutes*, p < 0.001). These findings are consistent with previous studies in which Ch-AOMK displayed preferential labeling of *Bacteroidete*s in colon luminal contents, likely due to the preference of these bacteria for cholic acid substrates ^34^. These results highlight that BSH-ATLAS can identify gut microbiota responsible for BSH activities in the intact murine intestines.

**Figure 4.**
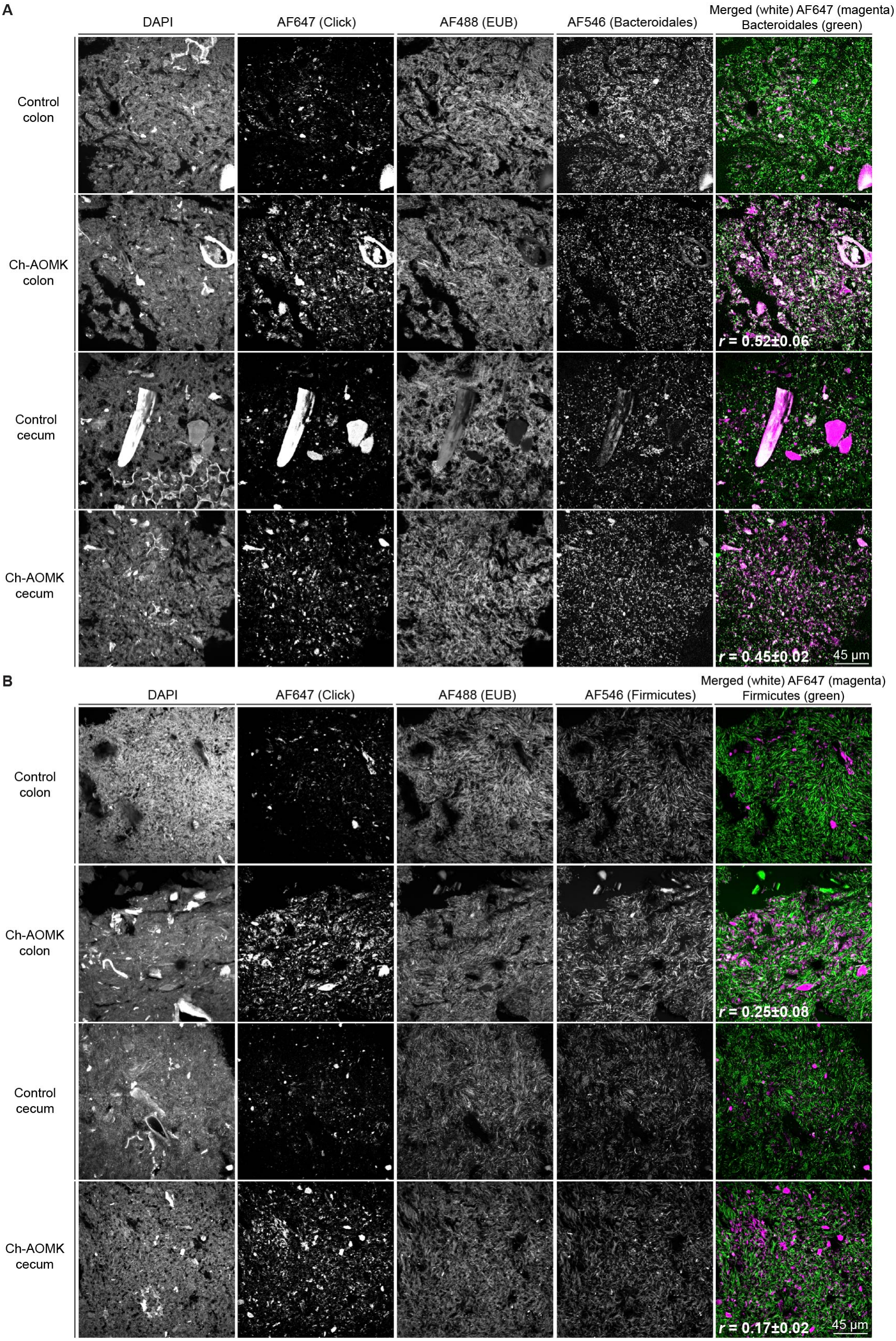
BSH-ATLAS enables imaging and identification of BSH activity in the murine intestines. (A) Wildtype C57BL/6 mice were treated with vehicle (DMSO) or Ch-AOMK (100 mg/kg, oral gavage). After 8 h, colon and cecum tissues were paraffin-embedded after fixation and sectioned. Samples were tagged by CuAAC with AzDye647-alkyne and stained with DAPI and FISH probes, EUB338 (eubacteria), and either (A) Bac303 (*Bacteroidales*), or (B) an equimolar mix of LGC354A, LGC354B, LGC354C, and Erec482 (Firm, *Firmicutes*). Shown are representative images from three independent experiments. Pearson’s correlation coefficients (r) were calculated for n = 9 images per treatment group and reported as mean ± SD. One-way ANOVA with post hoc Tukey test: p < 0.001 for Ch-AOMK colon Bac303 vs. Firm FISH probes and p < 0.001 Ch-AOMK cecum Bac303 vs. Firm FISH probes.

## Conclusions

We report BSH-ATLAS, an activity-based imaging technology that concurrently visualizes important gatekeeping BSH activity coupled with bacterial taxonomic classification within the intact gut microbiota. This chemical approach is based on an activity-based imaging strategy that utilizes clickable ABPs to fluorescently tag enzyme active sites with a fluorophore, while employing FISH using oligonucleotide probes with orthogonal fluorophores to determine bacterial taxonomy based on 16S rRNA. We first demonstrated that the chemical probe Ch-AOMK can image BSH activity in bacterial cultures overexpressing BSH and endogenous BSH activity from human gut anaerobes. Then, we employed BSH-ATLAS to localize BSH activities in mouse intestinal tissue containing the intact gut microbiota. These studies revealed that BSH activity due to Ch-AOMK labeling is increased in the colon compared to the cecum, which is consistent with previous reports ^28,29^. Finally, we used BSH-ATLAS to simultaneously image BSH activity and identify BSH-active bacteria in the gut microbiota within their native gut environment. As the dominant phyla in the gut, *Bacteroidetes* and *Firmicutes* constitute the greatest *bsh* gene abundance in metagenomic assemblies, and we found that the majority of Ch-AOMK labeling in the large intestines derive from BSH enzymes expressed by *Bacteroidales* ^34^. These results are consistent with previous findings that this ABP preferentially labels *Bacteroidetes*, likely due to their BSH substrate preferences ^34^.

Current technologies to image the gut microbiota rely on fluorescent probes that target nucleic acids, genetic engineering of fluorescent proteins fused to proteins of interest, metabolic labels that target proteins and oligosaccharides, or fluorescently labeled antibiotic-based probes that target specific molecules within bacteria ^43^. Our studies highlight a complementary strategy involving activity-based, clickable probes in concert with imaging technologies that encompass FISH to determine localization and identification of enzymatic activities within whole tissues. To our knowledge, BSH-ATLAS is the first example of a method visualizing enzymatic activity within the intact gut microbiota, as existing strategies employing activity-based tagging have focused on isolated cultures of gut bacteria ^44^. This technology has elucidated the biogeography of BSH activity in different regions of the large intestine and that these activities are provided by multiple different bacterial taxa in the mouse gut microbiota, underscoring the collective metabolic activities in bile acid metabolism contributed by the microbial community. These studies serve as a proof of concept that ABPs can reveal enzymatic activities in situ with spatiotemporal precision and serve as a generalizable framework for imaging of alternative enzymatic activities beyond BSH. These results further lay the foundation to expand BSH-ATLAS beyond traditional FISH to encompass cutting-edge spatial genomic technologies that map complex microbial communities in their native environment with greater taxonomic depth ^45^. In the future, we envision applications of our technology to visualize changes in BSH activity during different disease states to help reveal functional roles of the gut microbiota based on their spatial organization within the intact intestinal tissues. These findings would enable the development of potential diagnostics or evaluation of therapeutic candidates for treating many diseases that feature dysregulated bile acid metabolism.

## Acknowledgements

We are grateful to the Arnold and Mabel Beckman Foundation (Beckman Young Investigator Award to P.V.C.) and the Alfred P. Sloan Foundation (Sloan Research Fellowship to P.V.C.) for support. This work was supported by a grant from the National Institutes of Health (NIH R35GM133501). This work made use of the Cornell University NMR Facility, which is supported, in part, by the NSF through MRI award CHE-1531632. We thank K. Simpson and his lab members for helpful discussions. We also acknowledge S. Scott, C. Gordon, E. Johnson and members of the the Johnson Lab for technical assistance and R. Hamchand for editing the manuscript. Finally, we thank the Weill Institute for Cell and Molecular Biology for additional resources and reagents.

## Author contributions

Q. Zheng, B. Parasar, and P. Chang designed the research and analyzed the data. Q. Zheng, B. Parasar, N. Yatskar, H. Kim, and J. Morales performed the research. Q. Zheng and P. Chang wrote the manuscript.

## Supporting Information

Figures S1-S6 and Table S1 (FISH probes). Additional experimental details, materials, and methods.

## References

(1) Yang, X.; Hang, H. C. Chemical Genetic Approaches to Dissect Microbiota Mechanisms in Health and Disease. Science 2024, 386, eado8548.

(2) Wilson, M. R.; Jiang, Y.; Villalta, P. W.; Stornetta, A.; Boudreau, P. D.; Carrá, A.; Brennan, C. A.; Chun, E.; Ngo, L.; Samson, L. D.;, et al. The Human Gut Bacterial Genotoxin Colibactin Alkylates DNA. Science 2019, 363, eaar7785.

(3) Koppel, N.; Balskus, E. P. Exploring and Understanding the Biochemical Diversity of the Human Microbiota. Cell Chem. Biol. 2016, 23 (1), 18–30.

(4) Silpe, J. E.; Balskus, E. P. Deciphering Human Microbiota − Host Chemical Interactions. ACS Cent. Sci. 2021, 7, 20–29.

(5) Donia, M. S.; Fischbach, M. A. Small Molecules from the Human Microbiota. Science 2015, 349 (6246), 1254766.

(6) Dorrestein, P. C.; Mazmanian, S. K.; Knight, R. Finding the Missing Links among Metabolites, Microbes, and the Host. Immunity 2014, 40 (6), 824–832.

(7) Belkaid, Y.; Hand, T. W. Role of the Microbiota in Immunity and Inflammation. Cell 2014, 157 (1), 121–141.

(8) Ansaldo, E.; Farley, T. K.; Belkaid, Y. Control of Immunity by the Microbiota. Annu. Rev. Immunol. 2021, 39, 449–479.

(9) Begley, M. Ã. ire; Gahan, C. G. M.; Hill, C. The Interaction between Bacteria and Bile. FEMS Microbiol. Rev. 2005, 29 (4), 625–651.

(10) Cho, I.; Blaser, M. J. Applications of Next-Generation Sequencing: The Human Microbiome: At the Interface of Health and Disease. Nat. Rev. Genet. 2012, 13 (4), 260–270.

(11) Dantas, G.; Sommer, M. O. A.; Degnan, P. H.; Goodman, A. L. Experimental Approaches for Defining Functional Roles of Microbes in the Human Gut. Annu. Rev. Microbiol. 2013, 67 (1), 459–475.

(12) Ridlon, J. M.; Kang, D.-J.; Hylemon, P. B. Bile Salt Biotransformations by Human Intestinal Bacteria. J. Lipid Res. 2006, 47 (2), 241–259.

(13) Joyce, S. A.; Gahan, C. G. M. Bile Acid Modifications at the Microbe-Host Interface: Potential for Nutraceutical and Pharmaceutical Interventions in Host Health. Annu. Rev. Food Sci. Technol. 2016, 7 (1), 313–333.

(14) de Aguiar Vallim, T. Q.; Tarling, E. J.; Edwards, P. A. Pleiotropic Roles of Bile Acids in Metabolism. Cell Metab. 2013, 17 (5), 657–669.

(15) Cai, J.; Sun, L.; Gonzalez, F. J. Gut Microbiota-Derived Bile Acids in Intestinal Immunity, Inflammation, and Tumorigenesis. Cell Host Microbe 2022, 30 (3), 289–300.

(16) Lee, M. H.; Nuccio, S.; Mohanty, I.; Hagey, L. R.; Dorrestein, P. C.; Chu, H. How Bile Acids and the Microbiota Interact to Shape Host Immunity. Nat. Rev. Immunol. 2024, 24, 798–809.

(17) Perino, A.; Schoonjans, K. Metabolic Messengers: Bile Acids. Nat. Metab. 2022, 4 (4), 416–423.

(18) Sinha, S. R.; Haileselassie, Y.; Nguyen, L. P.; Tropini, C.; Wang, M.; Becker, L. S.; Sim, D.; Jarr, K.; Spear, E. T.; Singh, G.;, et al. Dysbiosis-Induced Secondary Bile Acid Deficiency Promotes Intestinal Inflammation. Cell Host Microbe 2020, 27, 659–670.

(19) Foley, M. H.; Flaherty, S. O.; Barrangou, R.; Theriot, C. M. Bile Salt Hydrolases : Gatekeepers of Bile Acid Metabolism and Host-Microbiome Crosstalk in the Gastrointestinal Tract. PLOS Pathog. 2019, 15, e1007581.

(20) Begley, M.; Hill, C.; Gahan, C. G. M. Bile Salt Hydrolase Activity in Probiotics. Appl. Environ. Microbiol. 2006, 72 (3), 1729–1738.

(21) Batta, A.; Salen, G.; Arora, R.; Shefer, S.; Batta, M.; Person, A. Side Chain Conjugation Prevents Bacterial 7-Dehydroxyation of Bile Acids. J. Biol. Chem. 1990, 265 (19), 10925–10928.

(22) Song, Z.; Cai, Y.; Lao, X.; Wang, X.; Lin, X.; Cui, Y.; Kalavagunta, P. K.; Liao, J.; Jin, L.; Shang, J.;, et al. Taxonomic Profiling and Populational Patterns of Bacterial Bile Salt Hydrolase (BSH) Genes Based on Worldwide Human Gut Microbiome. Microbiome 2019, 7 (1), 1–16.

(23) Rimal, B.; Collins, S. L.; Tanes, C. E.; Rocha, E. R.; Granda, M. A. Bile Salt Hydrolase Catalyses Formation of Amine-Conjugated Bile Acids. Nature 2024, 626, 859–863.

(24) Guzior, D. V; Okros, M.; Shivel, M.; Armwald, B.; Bridges, C.; Fu, Y.; Martin, C.; Schilmiller, A. L.; Miller, W. M.; Ziegler, K. M.;, et al. Bile Salt Hydrolase Acyltransferase Activity Expands Bile Acid Diversity. Nature 2024, 626, 852–858.

(25) Mohanty, I.; Mannochio-Russo, H.; Schweer, J. V.; El Abiead, Y.; Bittremieux, W.; Xing, S.; Schmid, R.; Zuffa, S.; Vasquez, F.; Muti, V. B.;, et al. The Underappreciated Diversity of Bile Acid Modifications. Cell 2024, 187, 1801–1818.

(26) Quinn, R. A.; Melnik, A. V; Vrbanac, A.; Fu, T.; Patras, K. A.; Christy, M. P.; Bodai, Z.; Belda-Ferre, P.; Tripathi, A.; Chung, L. K.;, et al. Global Chemical Effects of the Microbiome Include New Bile-Acid Conjugations. Nature 2020, 579 (7797), 123–129.

(27) Gentry, E. C.; Collins, S. L.; Panitchpakdi, M.; Belda-Ferre, P.; Stewart, A. K.; Carrillo Terrazas, M.; Lu, H.; Zuffa, S.; Yan, T.; Avila-Pacheco, J.;, et al. Reverse Metabolomics for the Discovery of Chemical Structures from Humans. Nature 2024, 626, 419–426.

(28) Marion, S.; Desharnais, L.; Studer, N.; Dong, Y.; Notter, M. D.; Poudel, S.; Menin, L.; Janowczyk, A.; Hettich, R. L.; Hapfelmeier, S.;, et al. Biogeography of Microbial Bile Acid Transformations along the Murine Gut. J. Lipid Res. 2020, 61 (11), 1450–1463.

(29) Kombala, C. J.; Agrawal, N.; Sveistyte, A.; Karatsoreos, I. N.; Van Dongen, H. P. A.; Brandvold, K. R. Profiling Rhythmicity of Bile Salt Hydrolase Activity in the Gut Lumen with a Rapid Fluorescence Assay. Org. Biomol. Chem. 2023, 21, 4028–4038.

(30) Shalon, D.; Culver, R. N.; Grembi, J. A.; Folz, J.; Treit, P. V.; Shi, H.; Rosenberger, F. A.; Dethlefsen, L.; Meng, X.; Yaffe, E.;, et al. Profiling the Human Intestinal Environment under Physiological Conditions. Nature 2023, 617 (7961), 581–591.

(31) Brandvold, K. R.; Weaver, J. M.; Whidbey, C.; Wright, A. T. A Continuous Fluorescence Assay for Simple Quantification of Bile Salt Hydrolase Activity in the Gut Microbiome. Sci. Rep. 2019, 9 (1), 1359.

(32) Khodakivskyi, P. V; Lauber, C. L.; Yevtodiyenko, A.; Bazhin, A. A.; Bruce, S.; Ringel-kulka, T.; Ringel, Y.; Bétrisey, B.; Torres, J.; Hu, J.;, et al. Noninvasive Imaging and Quantification of Bile Salt Hydrolase Activity : From Bacteria to Humans. Sci. Adv. 2021, 7 (February), eaaz9857.

(33) Tropini, C.; Earle, K. A.; Huang, K. C.; Sonnenburg, J. L. The Gut Microbiome: Connecting Spatial Organization to Function. Cell Host Microbe 2017, 21 (4), 433–442.

(34) Parasar, B.; Zhou, H.; Xiao, X.; Shi, Q.; Brito, I. L.; Chang, P. V. Chemoproteomic Profiling of Gut Microbiota-Associated Bile Salt Hydrolase Activity. ACS Cent. Sci. 2019, 5 (5), 867–873.

(35) Kato, D.; Boatright, K. M.; Berger, A. B.; Nazif, T.; Blum, G.; Ryan, C.; Chehade, K. A. H.; Salvesen, G. S.; Bogyo, M. Activity-Based Probes That Target Diverse Cysteine Protease Families. Nat. Chem. Biol. 2005, 1 (1), 33–38.

(36) Jones, B. V; Begley, M.; Hill, C.; Gahan, C. G. M.; Marchesi, J. R. Functional and Comparative Metagenomic Analysis of Bile Salt Hydrolase Activity in the Human Gut Microbiome. Proc. Natl. Acad. Sci. U. S. A. 2008, 105 (36), 13580–13585.

(37) Malarney, K. P.; Chang, P. V. Electrostatic Interactions Dictate Bile Salt Hydrolase Substrate Preference. Biochemistry 2023, 62 (21), 3076–3084.

(38) Bond, C.; Nair, P. P.; Gordon, M.; Reback, J. The Enzymatic Cleavage of the Carbon-Nitrogen Bond in 3α,7α,12α-Trihydroxy-5β-Cholan-24-Oylglycine. J. Biol. Chem. 1967, 242 (1), 7–11.

(39) Lambert, J. M.; Bongers, R. S.; Vos, W. M. De; Kleerebezem, M. Functional Analysis of Four Bile Salt Hydrolase and Penicillin Acylase Family Members in Lactobacillus Plantarum WCFS1. Appl. Environ. Microbiol. 2008, 74 (15), 4719–4726.

(40) Adhikari, A. A.; Seegar, T. C. M.; Ficarro, S. B.; McCurry, M. D.; Ramachandran, D.; Yao, L.; Chaudhari, S. N.; Ndousse-Fetter, S.; Banks, A. S.; Marto, J. A.;, et al. Development of a Covalent Inhibitor of Gut Bacterial Bile Salt Hydrolases. Nat. Chem. Biol. 2020, 16, 318–326.

(41) Welch, J. L. M.; Hasegawa, Y.; McNulty, N. P.; Gordon, J. I.; Borisy, G. G. Spatial Organization of a Model 15-Member Human Gut Microbiota Established in Gnotobiotic Mice. Proc. Natl. Acad. Sci. U. S. A. 2017, 114 (43), E9105–E9114.

(42) Earle, K. A.; Billings, G.; Sigal, M.; Lichtman, J. S.; Hansson, G. C.; Elias, J. E.; Amieva, M. R.; Huang, K. C.; Sonnenburg, J. L. Quantitative Imaging of Gut Microbiota Spatial Organization. Cell Host Microbe 2015, 18 (4), 478–488.

(43) Lin, L.; Du, Y.; Song, J.; Wang, W.; Yang, C. Imaging Commensal Microbiota and Pathogenic Bacteria in the Gut. Acc. Chem. Res. 2021, 54, 2076–2987.

(44) Guzman, E. T.; Paul, A.; Moulton, K. D.; Calles-garcia, D. E.; Cooper, M.; Dicerbo, L. J.; Maji, S.; Stemmler, E. A.; Kulkarni, S. S.; Dube, D. H. Development of Fluorogenic Probes to Detect Glycan-Degrading Enzymes in Bacteria. ACS Infect. Dis. 2026, 12, 2778–2787.

(45) Shi, H.; Shi, Q.; Grodner, B.; Lenz, J. S.; Zipfel, W. R.; Brito, I. L.; De Vlaminck, I. Highly Multiplexed Spatial Mapping of Microbial Communities. Nature 2020, 588 (7839), 676–681.

