## Supporting Information for "Mapping the biogeography of bile acid metabolism in the gut with activity-based imaging"

*Correspondence:
Prof. Pamela V. Chang
Department of Microbiology and Immunology
Department of Chemistry and Chemical Biology
930 Campus Road
VMC C4-185
Ithaca, NY 14853
Email: pamela.chang@cornell.edu

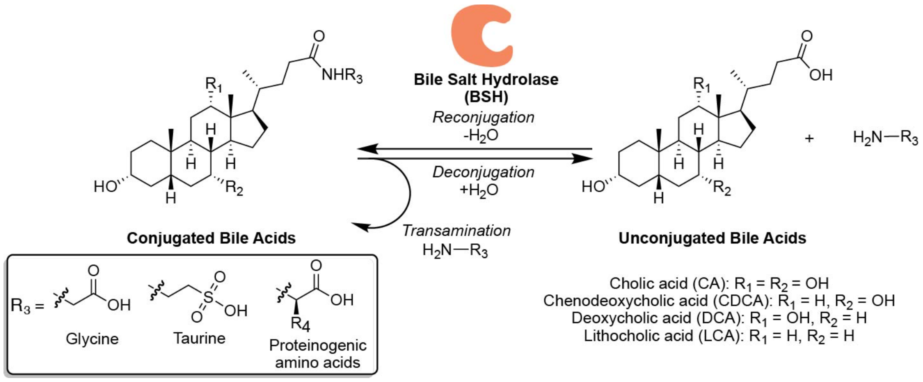


**Figure S1.** Bile salt hydrolase (BSH) carries out the deconjugation reaction of glyco- and tauro-conjugated bile acids, which is the first major step of secondary bile acid metabolism in the intestines, and is also capable of carrying out the reconjugation of a wide variety of amino acids.

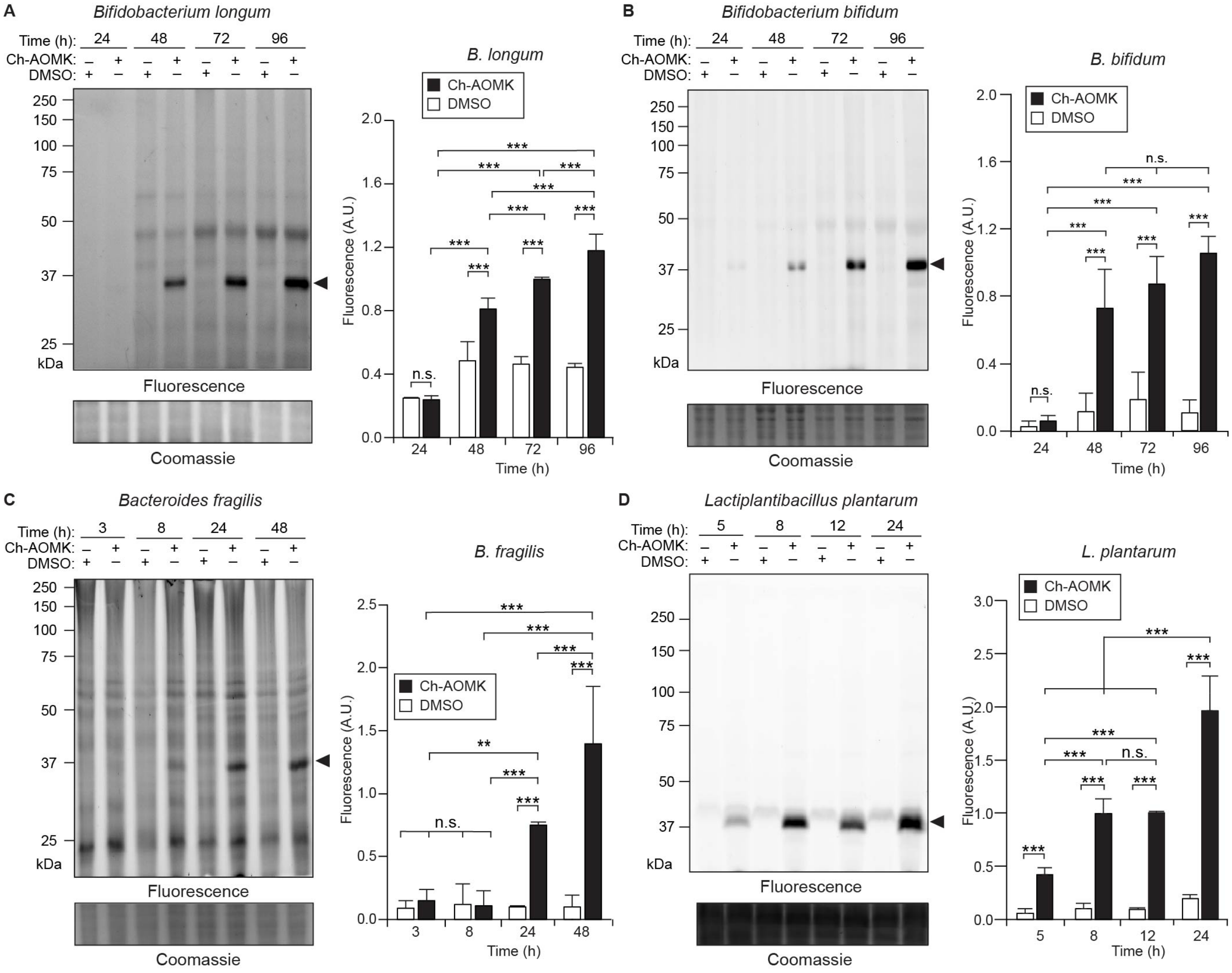


**Figure S2.** Ch-AOMK reveals that BSH activity is up-regulated during anaerobic bacterial growth. (A) *B. longum*, (B) *B. bifidum*, (C) *B. fragilis*, and (D) *L. plantarum* were cultured at 37 °C, harvested at different timepoints (indicated), lysed, and incubated with Ch-AOMK (100 μM) or DMSO (vehicle) for 16 h. After CuAAC tagging with AzDye488-alkyne, samples were separated by SDS-PAGE and visualized by in-gel fluorescence. Coomassie staining served as a loading control. Arrows indicate BSH at 35-37 kDa. A.U. = arbitrary unit. Error bars represent the standard deviation from the mean. One-way ANOVA with post hoc Tukey test: ** $p < 0.01$, *** $p < 0.001$, n.s. = not significant, $n = 3$.

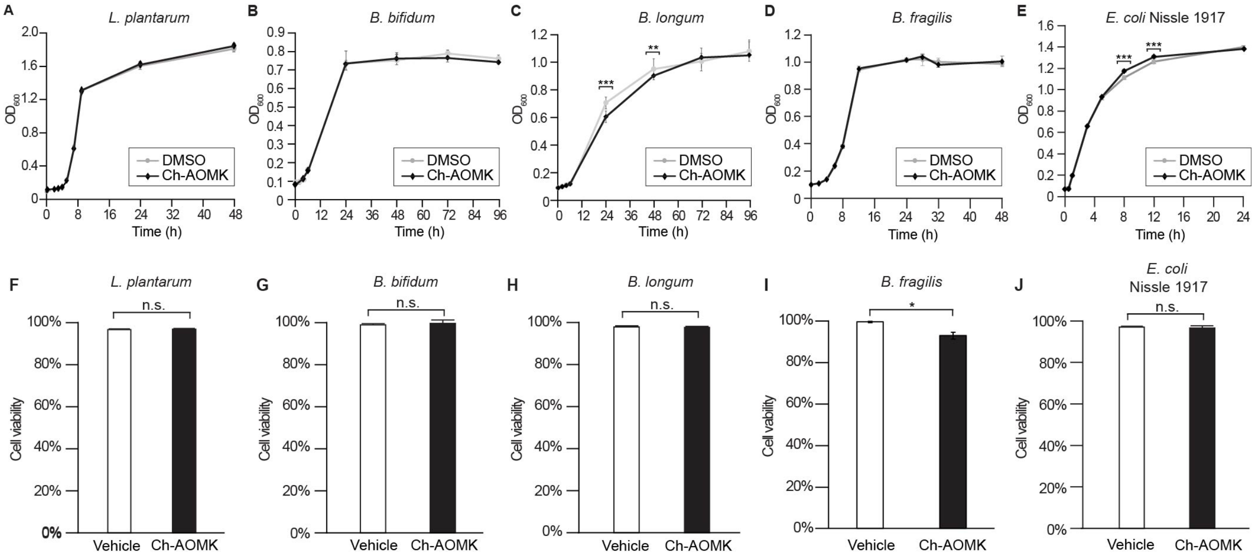



**Figure S3.** Ch-AOMK is not toxic to gut anaerobes. (A-E) Growth curves of gut anaerobes incubated with Ch-AOMK (100 μM) or DMSO (vehicle) as measured by $OD_{600}$ readings. (A) *L. plantarum*, (B) *B. bifidum*, (C) *B. longum*, and (E) *E. coli* Nissle 1917 overnight cultures were subcultured before probe treatment. (D) *B. fragilis* was subcultured after overnight growth and cultured to stationary phase before probe treatment for another 24 h. (F-J) Propidium iodide cell viability assay of bacteria after incubation with Ch-AOMK (100 μM) or vehicle at 37 °C for 16 h for (F) *L. plantarum* and (J) *E. coli* Nissle 1917, or 24 h for (G-I) *B. bifidum*, *B. longum*, and *B. fragilis*. Error bars represent the standard deviation from the mean. One-way ANOVA with post hoc Tukey test: * $p < 0.05$, ** $p < 0.01$, *** $p < 0.001$, n.s. = not significant, $n = 3$.

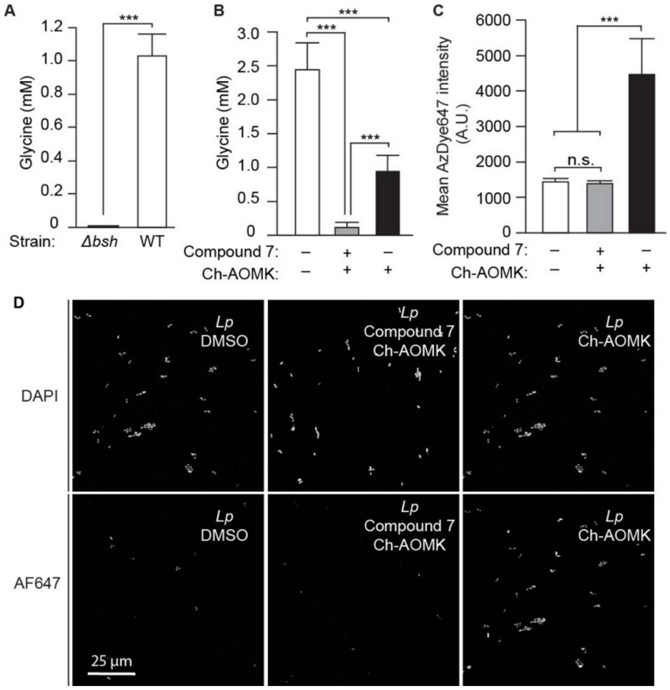


**Figure S4.** *L. plantarum* Δ*bsh1* Δ*bsh2* Δ*bsh3* Δ*bsh4* strain lacks BSH activity, and *L. plantarum* WT BSH activity can be inhibited by a BSH pan-inhibitor. (A) *L. plantarum* WT and Δ*bsh1* Δ*bsh2* Δ*bsh3* Δ*bsh4* strains were cultured for 24 h, harvested, lysed, and incubated with sodium glycocholate (3 mM) for 30 min. Glycine formation was quantified by a ninhydrin assay. (B) *L. plantarum* was cultured for 3 h with BSH pan-inhibitor (Compound 7, 10 μM) or DMSO (vehicle), followed by incubation for 16 h with Ch-AOMK (100 μM) or DMSO (vehicle). The bacteria were harvested, lysed, and incubated with sodium glycocholate (3 mM) for 30 min. Glycine formation was quantified by a ninhydrin assay. (C-D) *L. plantarum* cultures were incubated with BSH pan-inhibitor (Compound 7, 10 μM) or DMSO (vehicle) for 3 h, followed by Ch-AOMK (100 μM) or DMSO (vehicle) for 16 h. Labeled bacteria were tagged by CuAAC with AzDye647-alkyne, (C) analyzed by flow cytometry, and (D) imaged by confocal microscopy after DAPI staining. A.U. = arbitrary unit. Error bars represent the standard deviation from the mean. One-way ANOVA with post hoc Tukey test: *** $p < 0.001$, n.s. = not significant, $n = 3$.

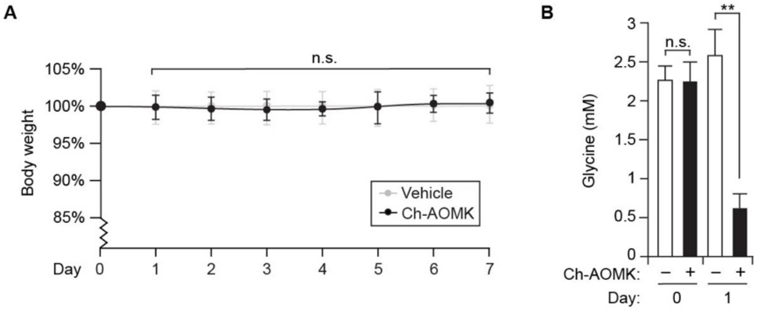



**Figure S5.** Ch-AOMK is not toxic to mice. (A-B) C57BL/6 mice (n = 5) were treated with Ch-AOMK (100 mg/kg, oral gavage) or DMSO (vehicle) daily for 7 d. (A) Changes in body weight were measured. (B) Fecal bacteria were harvested, lysed, and incubated with sodium glycocholate (10 mM) for 2 h. Glycine formation was quantified by a ninhydrin assay. Error bars represent the standard deviation from the mean. One-way ANOVA with post hoc Tukey test: ** $p < 0.01$, n.s. = not significant, n = 3.

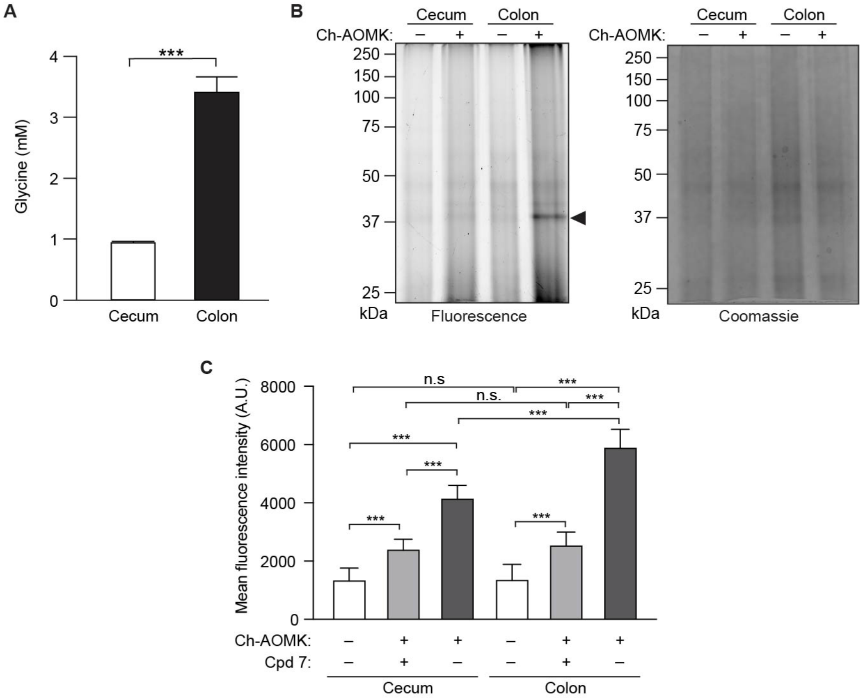



**Figure S6.** BSH activity in the murine large intestine is higher in the colon compared to the cecum. The cecum and colon were harvested from C57BL/6 mice (n = 5). (A) Bacteria isolated from cecal and colonic contents were lysed and incubated with sodium glycocholate (10 mM) for 1 h. Glycine formation was quantified by a ninhydrin assay. Alternatively, (B) fecal bacterial lysates were incubated with Ch-AOMK (500 μM) for 24 h, followed by CuAAC tagging with AzDye647-alkyne. Samples were then separated by SDS-PAGE and visualized by in-gel fluorescence. Coomassie staining served as a loading control. Arrowhead indicates the expected size of BSHs (37 kDa). (C) Mean fluorescence intensity (A.U.) of confocal images from Figure 3. A.U. = arbitrary units. Error bars represent the standard deviation from the mean. One-way ANOVA with post hoc Tukey test: *** $p < 0.001$, (A-B) n = 3, (C) n = 9.

### General Materials:

Sodium acetate, sodium carbonate, hemin, propidium iodide, paraformaldehyde, NP-40, Triton X-100, and Nycodenz were purchased from VWR. Trichloroacetic acid (TCA), sodium dodecyl sulfate (SDS), copper (II) sulfate pentahydrate, yeast extract, and sodium ascorbate were purchased from Fisher Scientific. Isopropyl β-D-1-thiogalactopyranoside (IPTG), dithiothreitol (DTT), phenylmethanesulfonyl fluoride (PMSF), 2-mercaptoethanol, L-cysteine were purchased from Sigma Aldrich. 4-[[bis[[1-(1,1-dimethylethyl)-1H-1,2,3-triazol-4-yl]methyl]amino]methyl]-1H-1,2,3-triazole-1-acetic acid (BTTAA), AZDye488-alkyne, AZDye647-alkyne were purchased from Click Chemistry Tools. Zirconia/silica beads (0.1 mm diameter) were obtained from BioSpec Products. Precision Plus Protein™ All Blue Standards ladder was purchased from Bio-Rad. Bovine serum albumin (BSA) was obtained from Amresco. Bifidobacterium broth was purchased from HIMedia (M1395-500G), and brain heart infusion (BHI) broth was purchased from VWR. Lactobacilli MRS Broth was obtained from Hardy Diagnostics. FISH hybridization probes (EUB338, Bac303, LGC354A, LGC354B, LGC354C, Erec482) coupled with fluorophores (AlexaFluor488 or AlexaFluor546) were purchased from Integrated DNA Technologies (IDT). Prolong Diamond Antifade mountant with DAPI and Slowfade Gold Antifade Mountant were purchased from Thermo Scientific.

Reverse phase HPLC was performed using a Shimadzu system equipped with a CBM-20A controller, SPD20AV UV-Vis detector, LC-20AR liquid chromatograph unit, FRC-10A fraction collector, and an Epic Polar 5 µm 120 Å C18 analytical column (4.6 x 250 mm) at a flow rate of 1 mL/min or a preparative column (10 x 250 mm) at a flow rate of 20 mL/min. HPLC samples were filtered with a Millex-LH syringe filter equipped with a 0.45 µm PTFE membrane prior to injection. The water:acetonitrile gradient varied from 75:25 to 15:85 over 40 min with a curve value of -4, after which the gradient increased to 0:100 over 5 min at a linear rate and remained at 0:100 for an additional 22 min. Imaging was performed on a Zeiss LSM 800 confocal laser scanning microscope equipped with 20X 0.8 NA, 40X 1.4 NA, and 63X 1.4 NA Plan Apochromat objectives, 405, 488, 561, and 640 nm solid-state lasers, and two GaAsP PMT detectors. Image analysis was performed using the Zeiss Zen Blue 2.3 and FIJI software packages. Images shown are maximum intensity z-projection images, and analysis was performed using FIJI. Flow cytometry was performed on a BD FACS Accuri C6 Plus. UV absorbance measurements were acquired on a Bio-Tek PowerWave XS microplate spectrophotometer. The anaerobic chamber (Coy Lab, model AC16-113) was maintained under the gas composition: 3% hydrogen, 20% carbon dioxide, and 77% nitrogen. Coy Lab (model 2000) incubator was used inside the anaerobic chamber for the growth of anaerobic bacteria.

### Mice:

C57BL/6 mice were purchased from Jackson Laboratories and bred in house at the animal facility of Cornell University. Mice were used at 8-15 weeks of age in accordance with the guidelines of the Institutional Animal Care and Use Committee and the Cornell Center for Animal Resources and Education (Protocol Number 2015-0069). Mice were co-housed for 7 d prior to use. Mice were all fed a sterilized diet (LabDiet 5058, St. Louis, MO) ad libitum.

### Bacterial Cultures:

*Bifidobacterium longum* subsp. *infantis* (ATCC 15697) and *Bifidobacterium bifidum* (DSM 20456) were cultured anaerobically in Bifidobacterium broth at 37 °C. *Lactiplantibacillus plantarum* (WCFS1 and NZ5332, NIZO (Netherlands)) and *Bacteroides fragilis* ATCC 25285 were cultured anaerobically in Lactobacilli MRS broth and BHIS medium (37 g/L Bacto brain heart infusion, 10 g/L yeast extract, 0.5 g/L L-cysteine, 5 μg/mL hemin, and 1 μg/mL vitamin K), respectively, at 37 °C.

### FACS Analysis and Confocal Imaging of *Escherichia coli* Overexpressing *Clostridium perfringens* BSH:

The previously reported pET-21b expression plasmid containing *C. perfringens* wildtype (WT) or C2S BSH was introduced into *E. coli* Rosetta BL21 competent cells and grown overnight on LB agar plates with ampicillin (50 μg/mL) [37,44]. Resulting colonies were picked and cultured in 5 mL of Terrific Broth (12 g/L Bacto Tryptone, 23.9 g/L yeast extract, 8 ml/L glycerol, 0.22 g/L $KH_2PO_4$, 0.94 g/L $K_2HPO_4$) with ampicillin (50 μg/mL) at 37 °C to an $OD_{600}$ of 0.5-0.6. BSH expression was induced by the addition of IPTG (0.1 mM). The bacteria were incubated with 100 μM of Ch-AOMK or DMSO (vehicle) and shaking (220 rpm) at 18 °C for 18 h, followed by shaking (100 rpm) at 37°C for 8 h. Bacterial cells were harvested from cultures via centrifugation at 10,000 x g for 3 min at 4°C, washed 3 x 1 mL PBS, and fixed with fixation buffer (4% paraformaldehyde and 1% NP-40 in 1X PBS) for 10 min at RT. After fixation, bacterial cells were washed 3 x 1 mL PBS and permeabilized in 1X PBS with 0.3% Triton X-100 (PBST) for 30 min at RT. Cells were then resuspended in 50:50 (v/v) methanol:PBST, 100% methanol, and washed with 2 x 1 mL 1X PBS.

Reagents for Cu(I)-catalyzed azide-alkyne cycloaddition (CuAAC) were added into a click chemistry master mix in the following final concentrations: 0.5 mM BTTAA, 1.6 mM $CuSO_4$, 10 μM AZDye488-alkyne (Click Chemistry Tools), and 8 mM sodium ascorbate, in a final reaction volume of 200 μL per sample. Click reactions were performed for 2 h at 37 °C under Ar gas. To quench the click reaction, cells were washed 3x with 1X PBS and resuspended in 1X PBS before analysis by flow cytometry using the FITC channel on a BD Accuri C6 Plus Flow Cytometer. Alternatively, labeled bacterial cells were resuspended in 1X PBS, dried on a slide, and mounted with Prolong Diamond Antifade mountant with DAPI overnight before confocal imaging.

### Activity-based Imaging of BSH Activity in Anaerobes:

For *B. longum*, *B. bifidum*, and *B. fragilis*, bacteria were grown as described above in 1 mL broth at 37 °C for 24 h, before 100 μM of Ch-AOMK or DMSO (vehicle) was added to live cultures and incubated for another 24 h. For *L. plantarum*, bacteria were grown anaerobically for 8 h before 16 h incubation with 100 μM of Ch-AOMK or DMSO (vehicle). After Ch-AOMK labeling, bacterial cells were harvested anaerobically by centrifugation (10,000 x g, 5 min, RT), and washed 3x with degassed, sterile 1X PBS. Cells were fixed with fixation buffer (4% paraformaldehyde and 1% NP-40 in 1X PBS) for 10 min at RT before removing the cells from the anaerobic chamber.

Subsequent cell permeabilization, CuAAC, FACS analysis, and confocal imaging were carried out as described in the section “FACS Analysis and Confocal Imaging of *Escherichia coli* Overexpressing *C. perfringens* BSH.”

### Activity-based Imaging of BSH Activity in *E. coli* Nissle 1917:

*E. coli* Nissle 1917 was grown overnight on LB agar plates, and the resulting colonies were picked and cultured in 5 mL of LB medium for 6 h at 37 °C. After the culture reached stationary phase ($OD_{600}$ 1.0), it was then incubated with 100 μM of Ch-AOMK or DMSO (vehicle) for 16 h at 37 °C. Bacterial cells were harvested at 10,000 x g for 3 min at 4°C, washed 3 x 1 mL PBS, and fixed with fixation buffer (4% paraformaldehyde and 1% NP-40 in 1X PBS) for 10 min at RT. Subsequent cell permeabilization, CuAAC, FACS analysis, and confocal imaging were carried out as described in the section “FACS Analysis and Confocal Imaging of *Escherichia coli* Overexpressing *C. perfringens* BSH.”

### Activity-based Imaging of BSH Activity in *L. plantarum* WT with BSH Pan-inhibitor:

*L. plantarum* was anaerobically grown as described above in 1 mL broth at 37 °C for 5 h. Bacterial cultures were treated with 10 μM of BSH pan-inhibitor Compound 7 [45] or DMSO (vehicle) for 3 h at 37 °C. Afterwards, bacteria were treated with 100 μM of Ch-AOMK or DMSO (vehicle). After 16 h incubation at 37 °C, bacterial cells were harvested anaerobically by centrifugation (10,000 x g, 5 min, RT) and washed 3x with degassed, sterile 1X PBS. Subsequent cell fixation, permeabilization, CuAAC, FACS analysis, and confocal imaging were carried out as described in the section “FACS Analysis and Confocal Imaging of *Escherichia coli* Overexpressing *C. perfringens* BSH.”

**Anaerobic Bacterial Growth Curve with Ch-AOMK:**

*B. longum*, *B. bifidum*, *B. fragilis*, and *L. plantarum* were grown anaerobically as described above. After overnight growth, these cultures were diluted to a starting optical density at 600 nm ($OD_{600}$) of 0.1 in 5 mL of corresponding media supplemented with 100 μM of Ch-AOMK or DMSO (vehicle). $OD_{600}$ values were measured at corresponding timepoints during bacterial growth. For *B. fragilis*, bacterial culture was diluted to a starting $OD_{600}$ of 0.1 in 5 mL of BHIS and cultured for 24 h to $OD_{600}$ of 0.9 before the addition of 100 μM of Ch-AOMK or DMSO (vehicle). $OD_{600}$ were measured at corresponding timepoints during bacterial growth as described above.

### Propidium Iodide Staining of Labeled Bacteria:

The protocol was performed as described by the manufacturer, with some minor modifications. After treatment in an anaerobic chamber with 100 μM of Ch-AOMK or DMSO (vehicle) for 24 h for *B. bifidum*, *B. longum*, *B. fragilis*, or 16 h for *L. plantarum* and *E. coli* Nissle 1917 (aerobically), bacteria were spun down (10,000 x g, 5 min, RT) and washed 3x with degassed, sterile 1X PBS. Each bacterial sample was then diluted to $OD_{600}$ 0.1, and cell supernatants (100 μL) were removed for the subsequent steps. Then, propidium iodide (final concentration 8 ng/μL) was added to each sample, which were then incubated in the dark for 20 min. Samples were kept on ice prior to analysis via flow cytometry using the Cy3 channel on a BD Accuri C6 Plus Flow Cytometer.

### In-gel Fluorescence Assays with Anaerobes to Monitor BSH Activity:

*B. longum*, *B. bifidum*, *L. plantarum*, and *B. fragilis* were anaerobically grown as described above in 50 mL broth at 37 °C. Bacteria were grown for the indicated times and were harvested by centrifugation (4,500 x g, 30 min, 4 °C). Samples were flash frozen and stored at -80 °C until further use.

Bacterial pellets were washed 2x with cold 1X PBS and then resuspended in lysis buffer (20 mM sodium phosphate buffer, 1 mM EDTA, 10 mM DTT, 1 mM PMSF, pH 7.0, 300 μL final volume). The samples were then transferred to a 2 mL screwcap tube with 330 mg of Zirconia/silica beads. Samples were subjected to agitation on a bead beater at 2,400 rpm (6 x 1 min, with 3 min rest on ice in between). The samples were centrifuged at 4 °C, 17,000 x g for 15 min to remove the beads and cell debris. The supernatant for each sample was transferred into a 1.5 mL microfuge tube, and the protein concentrations were measured using the DC assay (Bio-Rad).

For in vitro labeling of BSH from anaerobe lysates, 200 μg of bacterial lysate was incubated with Ch-AOMK (100 μM) in 1 X reaction buffer (50 mM sodium acetate, 10 mM DTT, 1 mM PMSF, pH 5.5) for 24 h at 37 °C. After incubation, excess Ch-AOMK was removed by protein precipitation using a mix of 200 μL MeOH, 75 μL of $CHCl_3$, and 100 μL of $ddH_2O$. Samples were centrifuged at 4 °C, 17,000 x g for 10 min, washed 2x with 1 mL of MeOH, and centrifuged again at 17,000 x g for 10 min. After drying the protein pellets for 10 min at 37 °C, the samples were resuspended in 95 μL click buffer (0.1 M sodium phosphate, 4% SDS, pH 7.4) via vortexing.

For CuAAC tagging, reagents were added into a click chemistry master mix in the following final concentrations: 2 mM THPTA, 1 mM $CuSO_4$, 10 μM AZDye488-alkyne, and 50 mM sodium ascorbate, in a final reaction volume of 120 μL. Click reactions were performed for 2 h at 37 °C, then quenched via protein precipitation as previously described. Protein pellets were resuspended in 35 μL of 1X Laemmli buffer and boiled at 95 °C for 20 min, then analyzed by SDS-PAGE. Gels were destained (40% methanol, 50% acetic acid, 10% $ddH_2O$) on a rocker in the dark for 20 min, then visualized using a Bio-Rad ChemiDoc MP Imaging System. Lastly, gels were stained with Coomassie Brilliant Blue dye for 5 min, then destained (30% methanol, 5% acetic acid, 65% $ddH_2O$) overnight with gentle rocking prior to visualization using a Bio-Rad ChemiDoc MP Imaging System.

### In vitro BSH Activity Assays with *L. plantarum* WT and Δ*bsh1* Δ*bsh2* Δ*bsh3* Δ*bsh4* strain:

Assays were performed as described previously with some modification [46]. WT and Δ*bsh1* Δ*bsh2* Δ*bsh3* Δ*bsh4* *L. plantarum* were anaerobically grown as described above in 5 mL broth at 37 °C. Bacteria were grown for 24 h and then harvested by centrifugation (4,500 x g, 15 min, 4 °C). Bacterial pellets were washed 2x with cold 1X PBS before resuspension in lysis buffer (20 mM sodium phosphate buffer, 1 mM EDTA, 10 mM DTT, 1 mM PMSF, pH 7.0, 300 μL final volume). The sample was lysed as described above in the section “In-gel Fluorescence Assays with Anaerobes to Monitor BSH Activity.” After centrifugation (17,000 x g for 15 min at 4 °C), the supernatant for each sample was transferred into a 1.5 mL microfuge tube, and the protein concentrations were measured using the DC assay (Bio-Rad).

Bacterial lysate (10 μg) was added to ninhydrin assay buffer (50 mM sodium acetate, pH 5.5, 27 mM $\beta$-mercaptoethanol, 13.75 mM EDTA, 1 mM DTT) with 3 mM sodium glycocholate. The reactions were incubated for 30 min at 37 °C. Trichloroacetic acid (50 μL, 20% w/v) was added to quench the reaction, samples were centrifuged at 17,000 x g for 1 min to remove precipitate, and 20 μL of supernatant was removed for subsequent steps. Color development solution (100 μL of 4% w/v ninhydrin in 2-methoxyethanol, and 100 μL of 0.16% w/v $SnCl_2$ in 200 mM citrate buffer, pH 5) was added to the supernatant to a total volume of 220 μL, and samples were boiled at 95 °C for 20 min. For final absorbance measurements, 122 μL of each sample was removed and added to a 96-well plate, and $OD_{600}$ values were obtained for each.

### In vitro BSH Activity Assays with wildtype (WT) *L. plantarum* with BSH pan-inhibitor:

WT *L. plantarum* was anaerobically grown as described above in 1 mL broth at 37 °C for 5 h. Bacterial cultures were treated with 10 μM of BSH pan-inhibitor Compound 7 or DMSO (vehicle) for 3 h at 37 °C. Afterwards, bacteria were treated with 100 μM of Ch-AOMK or DMSO (vehicle) for 16 h at 37 °C. After overnight incubation, bacteria were harvested by centrifugation (4,500 x g, 15 min, 4 °C). Bacterial pellets were washed 2x with cold 1X PBS before resuspension in lysis buffer (20 mM sodium phosphate buffer, 1 mM EDTA, 10 mM DTT, 1 mM PMSF, pH 7.0, 300 μL final volume). The sample was lysed as described above in the section “In-gel Fluorescence Assays with Anaerobes to Monitor BSH Activity.” After centrifugation (17,000 x g for 15 min at 4 °C), the supernatant for each sample was transferred into a 1.5 mL microfuge tube, and the protein concentrations were measured using the DC assay (Bio-Rad).

Bacterial lysate (10 μg) was added to ninhydrin assay buffer (50 mM sodium acetate, pH 5.5, 27 mM $\beta$-mercaptoethanol, 13.75 mM EDTA, 1 mM DTT) with 3 mM sodium glycocholate. The reactions were incubated for 30 min at 37 °C. Trichloroacetic acid (50 μL, 20% w/v) was added to quench the reaction, samples were centrifuged at 17,000 x g for 1 min to remove precipitate, and 20 μL of supernatant was removed for subsequent steps. Color development solution (100 μL of 4% w/v ninhydrin in 2-methoxyethanol, and 100 μL of 0.16% w/v $SnCl_2$ in 200 mM citrate buffer, pH 5) was added to the supernatant to a total volume of 220 μL, and samples were boiled at 95 °C for 20 min. For final absorbance measurements, 122 μL of each sample was removed and added to a 96-well plate, and $OD_{600}$ values were obtained for each.

#### In vivo Toxicity of Ch-AOMK:

Mice were gavaged daily with either Ch-AOMK (100 mg/kg) or DMSO (vehicle) for 7 d. The mice were weighed daily.

#### In vitro BSH Activity Assays with Fecal Bacteria from Mice Treated with Ch-AOMK:

C57BL/6 mice were gavaged with 100 mg/kg of Ch-AOMK or DMSO (vehicle) for 1 d, and fecal samples were collected after the last gavage. Mouse cecal contents and fecal pellets were collected on dry ice, flash frozen, and stored in the -80 °C freezer until further use.

The following bacteria isolation procedure was carried out on ice whenever possible. Fecal pellets were weighed in sterile 15 mL conical tubes, and an equal weight of 3 mm glass beads was added. Degassed, chilled 1X PBS (3 mL for 1 g feces) was then added, the tubes tightly capped and sealed with parafilm, and the feces were crushed by vortexing for 10 min at 4 °C. The slurry was then centrifuged at 300 x g for 5 min at 4 °C. The supernatant was transferred to another 15 mL conical tube. PBS (1 mL for 1 g feces) was added to the pellets, and the mixture was resuspended by vortexing for 2 min, then centrifuged (300 x g for 5 min at 4°C). The supernatant was collected and combined from the two extractions into a clean vessel. Meanwhile, sterile Nycodenz solution (55% w/v, 500 μL) was added to 1.5 mL microfuge tubes, and 1 mL of the supernatant was carefully layered on top of the gradient. The biphasic solution was then centrifuged at 10,000 x g for 30 min at 4°C. After centrifugation, the top layer was carefully removed, leaving the middle layer of bacteria undisturbed. Then, the bacterial layer was carefully pipetted out and combined in a 15 mL conical tube. The collected bacteria were mixed thoroughly and aliquoted into multiple 1.5 mL microfuge tubes, each with 500 μL of volume. The bacteria were washed 2x with PBS (1 mL) by thorough resuspension, followed by centrifugation at 17,000 x g for 10 min at 4°C. The final pellet was resuspended in PBS containing 1 mM PMSF and 1 mM DTT (total volume of 200 μL), and the samples were transferred to a 2 mL screw cap tube containing 330 mg of 0.1 mm zirconia/silica beads. The samples were subjected to agitation on a bead beater at 2400 rpm (6 times, each cycle with 1 min beating, followed by 3 min on ice). The samples were then centrifuged at 17,000 x g for 30 min at 4°C, and the supernatant was transferred to a clean tube. The protein concentration was measured using the DC assay.

Bacterial lysate (10 μg) was added to assay buffer (50 mM sodium acetate, pH 5.5, 27 mM $\beta$-mercaptoethanol, 13.75 mM EDTA, 1 mM DTT) with 10 mM sodium glycocholate. The reactions were incubated for 2 h at 37 °C. Trichloroacetic acid (50 μL, 20% w/v) was added to quench the reaction, samples were centrifuged at 17,000 x g for 1 min to remove precipitate, and 20 μL of supernatant was removed for subsequent steps. Color development solution (100 μL of 4% w/v ninhydrin in 2-methoxyethanol, and 100 μL of 0.16% w/v $SnCl_2$ in 200 mM citrate buffer, pH 5) was added to the supernatant to a total volume of 220 μL, and samples were boiled at 95 °C for 20 min. For final absorbance measurements, 122 μL of each sample was removed and added to a 96-well plate, and $OD_{600}$ values were obtained for each.

### In situ Imaging of Mouse Gut Microbiota with BSH Pan-inhibitor and Fluorescence In Situ Hybridization (FISH) with EUB338:

C57BL/6 mice were treated with BSH pan-inhibitor (Compound 7, 10 mg/kg, oral gavage) or DMSO (vehicle). Three hours later, the mice were administered Ch-AOMK (100 mg/kg, oral gavage) or DMSO (vehicle). Eight hours after the final gavage, the colon tissues were collected at the time of euthanasia and fixed in neutral buffered formalin (NBF, pH 7.0) for 24 h. The tissue samples were transferred to 70% ethanol for 2 x 30 min bath, followed by 1 x 45 min bath in 95% ethanol and 2 x 30 min bath in 100% ethanol. The baths were followed by 30, 45 and 60 min baths in xylenes and 45, 60 and 60 min baths in paraffin at 60 °C. Samples were embedded in paraffin and cut to 4 μm sections for subsequent staining.

The tissue slides were deparaffinized by 3 x 10 min bath in xylenes, rehydrated by 100%, 95%, 70%, 50%, 30% ethanol baths for 5 min each. Then, samples were washed with 1% BSA/PBS before permeabilization in 1% NP-40 in PBS for 10 min, PBST for 3 x 10 min, 50:50 (v/v) methanol:PBST for 10 min, 100% methanol for 10 min, and washed with 2 x 1 mL 1X PBS.

For FISH hybridization, the slides were incubated at 50 °C for 4 h in hybridization buffer (20 mM Tris, 0.9 M NaCl, 0.1% SDS, pH 7.4) with EUB338 (5'-GCT GCC TCC CGT AGG AGT-3', 10 ng/μL) [40] coupled with AZDye-488. Slides were washed 1 x 10 min in hybridization buffer at 47 °C before CuAAC for 2 h at 37 °C with a click chemistry master mix (0.5 mM BTTAA, 1.6 mM $CuSO_4$, 10 μM AZDye647-alkyne (Click Chemistry Tools), and 8 mM sodium ascorbate).

Samples were washed 5x in 1% BSA in PBS and stained with 500 nM DAPI for 5 min, before mounting with SlowFade™ Gold Antifade Mountant (Thermo Scientific, S36940). The tissue slides were imaged on a Zeiss LSM 800 confocal laser scanning microscope with a 63 × oil-immersion objective. Pearson’s correlation coefficient ($r$) was determined using FIJI (ImageJ) to quantify colocalization on raw images. BacSpace software was used to quantify fluorescence intensity in the images [47].

### In situ Imaging of Mouse Gut Microbiota with FISH:

C57BL/6 mice were gavaged with 100 mg/kg of Ch-AOMK or DMSO (vehicle). After eight hours, colon tissues were collected at the time of euthanasia and fixed in NBF, pH 7.0 for 24 h. The tissue samples were transferred to 70% ethanol for 2 x 30 min bath, followed by 1 x 45 min bath in 95% ethanol, and 2 x 30 min bath in 100% ethanol. These baths were followed by 30, 45 and 60 min baths in xylenes and 45, 60 and 60 min baths in paraffin at 60 °C. Samples were embedded in paraffin and cut to 4 μm sections for subsequent staining.

The tissue slides were deparaffined by 3 x 10 min bath in xylenes, rehydrated by 100%, 95%, 70%, 50%, 30% ethanol bath for 5 min each. Then, samples were washed with 1% BSA/PBS before permeabilization in 1% NP-40 in PBS for 10 min, PBST for 30 min, 50:50 (v/v) methanol:PBST for 10 min, 100% methanol for 10 min, and washed with 2 x 1 mL 1X PBS.

For FISH hybridization, the slides were incubated at 50 °C for 4 h in hybridization buffer (20 mM Tris, 0.9 M NaCl, 0.1% SDS, pH 7.4) with EUB338 (5'-GCT GCC TCC CGT AGG AGT-3', 10 ng/μL) [40] coupled with AZDye-488 and either Bac303 (5’-CCA ATG TGG GGG ACC TT-3’, 10 ng/μL) [47] coupled with AZDye-546 or Firmicutes-specific FISH probes (see Table S1 below, 10 ng/μL) [47] coupled with AZDye-546. Slides were washed 1 x 10 min in hybridization buffer at 47 °C before CuAAC for 2 h at 37 °C with a click chemistry master mix (0.5 mM BTTAA, 1.6 mM $CuSO_4$, 10 μM AZDye647-alkyne (Click Chemistry Tools), and 8 mM sodium ascorbate).

**Table S1.** Firmicutes-specific FISH probes [47]

| | | |
| --- | --- | --- |
| LGC354A | 5’-GGAAGATTCCCTACTGC-3’ | Equal molar combination to target majority of *Firmicutes* |
| LGC354B | 5’-CGGAAGATTCCCTACTGC-3’ | |
| LGC354C | 5’-CCGAAGATTCCCTACTGC-3’ | |
| Erec482 | 5’-GCTTCTTAGTCAGGTACCG-3’ | |

Samples were washed 5x in 1% BSA in PBS and stained with 500 nM DAPI for 5 min, before mounting with SlowFade™ Gold Antifade Mountant (Thermo Scientific, S36940). The tissues slides were imaged on a Zeiss LSM 800 confocal laser scanning microscope. Samples were imaged with a 63× oil-immersion objective at excitation wavelengths of 640 nm, 561 nm, 488 nm, and 405 nm. Pearson’s correlation coefficient ($r$) was determined using FIJI (ImageJ) to quantify colocalization on raw images.

#### Statistical analysis:

Experiments were completed at least three independent times. Error bars signify standard deviation from the mean. Statistical significance was determined using one-way ANOVA followed by post-hoc Tukey’s test.

**References:**


1. B. Parasar, *et al.*, Chemoproteomic Profiling of Gut Microbiota-Associated Bile Salt Hydrolase Activity. *ACS Cent. Sci.* **5**, 867–873 (2019).
2. K. P. Malarney, P. V. Chang, Electrostatic interactions dictate bile salt hydrolase substrate preference. *Biochemistry* **62**, 3076–3084 (2023).
3. A. A. Adhikari, *et al.*, Development of a covalent inhibitor of gut bacterial bile salt hydrolases. *Nat. Chem. Biol.* **16**, 318–326 (2020).
4. C. Bond, P. P. Nair, M. Gordon, J. Reback, The enzymatic cleavage of the carbon-nitrogen bond in 3α,7α,12α-trihydroxy-5β-cholan-24-oylglycine. *J. Biol. Chem.* **242**, 7–11 (1967).
5. J. L. M. Welch, Y. Hasegawa, N. P. McNulty, J. I. Gordon, G. G. Borisy, Spatial organization of a model 15-member human gut microbiota established in gnotobiotic mice. *Proc. Natl. Acad. Sci. U. S. A.* **114**, E9105–E9114 (2017).
6. K. A. Earle, *et al.*, Quantitative Imaging of Gut Microbiota Spatial Organization. *Cell Host Microbe* **18**, 478–488 (2015).
